# Sexually Dimorphic Circuits for Reproductive Control in the *Drosophila* Nerve Cord

**DOI:** 10.64898/2026.12.18.775035

**Authors:** Jiayi Zhang, Danielle Christesen, Qiong Wang, Kaiyu Wang, Xin Zhou, C. Shan Xu, Song Pang, Harald F. Hess, Emily Manley, Michael Cook, Natalie Smith, Hideo Otsuna, Gary Huang, Michal Januszewski, Stuart Berg, Alexander S. Bates, Barry J. Dickson, Fei Wang

## Abstract

Reproduction requires tight coordination between an animal’s behaviour and internal physiology, mediated by sex-specific neural circuits that link the brain and reproductive organs. The lumbar spinal cord in vertebrates and the abdominal ganglion in invertebrates provide the nexus for neural signalling between the brain and reproductive tract. A critical step in understanding brain-body communication during reproduction is therefore to identify the sexually dimorphic circuits in these regions that coordinate reproductive behaviour and physiology. Here, we reconstruct a synapse-resolution connectome of the female *Drosophila* abdominal ganglion and compare it with connectomes from both sexes. We identify extensive sexual dimorphism in neuronal composition and synaptic connectivity. Whereas isomorphic neurons largely retain similar connectivity across sexes, sexually dimorphic neurons exhibit greater wiring divergence and preferentially connect with sex-specific or dimorphic partners, revealing an assortative organization of sex-specific circuits. Connectivity-based analyses further identify functional modules associated with reproductive behaviours. Finally, reconstruction of mating-state circuits reveals a parallel organization in females and males, in which mating-related signals are transmitted through ascending pathways to central mating-control circuits to regulate reproductive state. Together, our comparative connectomes reveal organizational principles by which cellular sexual dimorphism is assembled into functional circuits underlying sex-specific behaviours.

## Introduction

Animal behaviour requires coordinated interactions between the central nervous system and the peripheral organs it senses and controls. Sensory signals from the body convey information about the animal’s external environment and internal physiological state, whereas descending, motor and visceral pathways regulate movement and organ function. Elucidating the neural mechanisms that mediate such brain-body communication will reveal how an animal’s behaviour is coupled to its internal physiology. This tight interplay between behaviour and physiology is particularly critical in reproduction. Male and female reproductive behaviours are shaped by ascending signals from the reproductive organs, while descending signals from the brain control the movements of gametes, eggs, or embryos in the reproductive organs. Because reproductive behaviour and physiology differ profoundly between the sexes, the neural circuits that mediate their interaction typically constitute the most sexually dimorphic regions of the central nervous system. A detailed understanding of these circuits is therefore also essential for explaining the neural differences between males and females.

*Drosophila melanogaster* provides a powerful model system in which to explore the sexually dimorphic circuits that control brain-body interactions during reproduction. In this species, individual neurons and connections are highly stereotyped, complete wiring diagrams (connectomes) are emerging^1-5^, and genetic tools are available to selectively target specific cell types for optogenetic monitoring or manipulation of neuronal activity^6,7^. Moreover, the reproductive biology of *Drosophila* has been extensively studied in both the field and the laboratory, and some of the major descending and ascending neural pathways involved have been identified^8-12^. These pathways pass through the abdominal ganglion (AbG), the most posterior region of the *Drosophila* ventral nerve cord. The AbG receives sensory information from and provides motor and visceral outputs to the abdominal organs, including the reproductive organs^13-19^. Accordingly, some AbG functions are shared between the sexes, but it is also critically involved in sex-specific behaviours and physiology, including copulation, oviposition and mating-state-dependent processes. The AbG is also a prominent site of neural sexual differentiation, containing large populations of neurons expressing the sex-determination genes *fruitless* (*fru*) and *doublesex* (*dsx*)^20,21^.

Connectomics now provides an opportunity to examine the organization of neural sexual dimorphism at synaptic resolution. Recent comparisons of male and female *Drosophila* brain connectomes have shown that sex-specific and sexually dimorphic neurons are relatively sparse and concentrated in higher-order integrative centers, whereas much of the sensory and motor periphery is shared between the sexes^5^. The AbG presents a distinct setting, combining extensive neural sexual differentiation with direct sensory, motor and visceral connections to sexually differentiated reproductive organs. How these cellular differences are reflected in synaptic connectivity, and how sexually differentiated circuits are organized in relation to the neural circuits shared between the sexes, remain largely unknown.

Here, we present FAbG, a synapse-resolution connectome of the female *Drosophila* AbG reconstructed by focused ion beam scanning electron microscopy (FIB-SEM)^22-24^. By comparing FAbG with three independently generated connectomes, we distinguish within-sex variation from reproducible differences between sexes in neuronal composition and connectivity. We uncover extensive sexual dimorphism in both cellular composition and synaptic wiring, with sexually differentiated neurons showing greater connectivity divergence and preferentially connecting with other sex-specific or dimorphic neurons. Connectivity-based analyses further reveal functional circuit modules associated with sex-specific reproductive behaviours. Finally, reconstruction of reproductive-state circuits in females and males reveals a parallel organization in which signals associated with mating and ejaculation are conveyed from the reproductive system through ascending pathways in the AbG to central control circuits in the brain, which in turn recruit descending pathways to reshape subsequent reproductive behaviours. Together, our findings reveal organizational principles of neural sexual dimorphism and show how sexually differentiated body–brain circuits link reproductive events to persistent changes in behavioural state.

## Results

### Generation of the FAbG connectome

We used focused ion beam scanning electron microscopy (FIB-SEM^22-24^) to acquire a 130mm x 130mm x 260mm image volume of the female abdominal ganglion at 8 x 8 x 8nm isotropic resolution (Figure 1A). Neurons were automatically segmented and manually proofread using established procedures^25^. Pre-synaptic T-bars and post-synaptic densities (PSDs) were automatically detected^26^ and filtered to provide balanced precision and recall rates of 90% for T-bars and 70% for PSDs. The resulting FAbG connectome graph consists of 2,058,658 synaptic connections between 4,176 proofread neurons. 96% of T-bars and 44% of PSDs are associated with proofread neurons, with 42% of T-bar-PSD connections proofread on both sides. By this latter metric, our FAbG connectome has comparable quality to the connectomes of the male VNC (MANC, 42%^2^) and whole CNS (37%^5^), and considerably higher than those of the female VNC (FANC, 6%^3^) and whole CNS (21%^4^).

**Figure 1.**
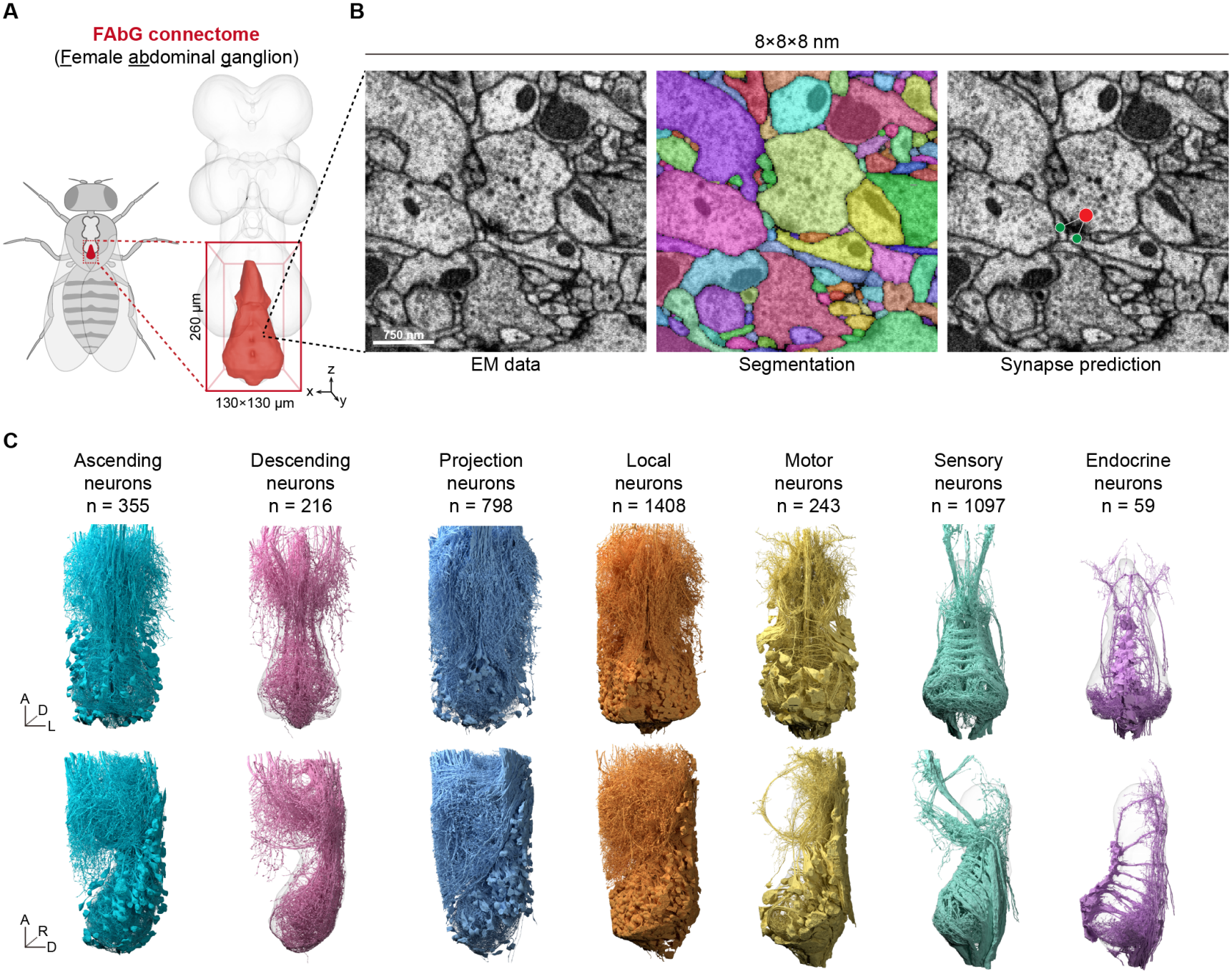
An EM connectome of female abdominal ganglion. (A) Outlines of the reconstructed female abdominal ganglion (FAbG) volume. (B) Examples of the EM image data, neuron segmentation, and synapse prediction (left to right). Red dot, pre-synaptic site. Green dots, post-synaptic sites. (C) Neuron annotation of super-class based on their projection pattern and general functions. A, anterior. D, dorsal. L, left. R, right.

We classified the 4176 neurons in FAbG into 355 ascending neurons (ANs, somas in VNC, projections to brain), 216 descending neurons (DNs, somas in brain, projections to AbG), 798 projection neurons (PNs, projections to or from other VNC regions), 1408 local interneurons (LNs, contained entirely within the volume), 243 motor neurons (MNs), 1097 sensory neurons (SNs), and 59 endocrine neurons (ENs) (Figure 1C).

### Sex differences in the abdominal ganglion

With the completion of the FAbG connectome, the abdominal ganglion becomes the first region of the *Drosophila* CNS for which multiple connectomes are now available for both sexes: 2 males (MANC^2^, and maleCNS^5^), and 2 females (BANC^4^, and FAbG). This provided us with a unique opportunity to discriminate stereotyped differences between sexes from idiosyncratic differences between samples. To this end, we matched neuronal morphologies in FAbG to those in MANC and BANC using NBLAST^27^ and manual inspection. For the MANC–MaleCNS comparison, we reevaluated the existing AbG matching results^5^ according to our annotation criteria and included the revised matches in the subsequent analyses. In this analysis, we defined cell types in FAbG following the convention of grouping cells of very similar morphologies and the same predicted neurotransmitter class and developmental lineage. These FAbG cell types closely aligned with the cell types previously defined in the MANC and BANC volumes^2,4^.

For males, 791 cell types could be identified in both the MANC and maleCNS abdominal ganglia. For females, 895 cell types were found in both BANC and FAbG. Fewer than 8.1% of cell types in one sample had no clear morphological match in the other sample of the same sex, most of these being sensory, motor, or local neurons (Figure 2C). These unmatched cells might reflect individual variability, or be due to errors in segmentation or proofreading errors.

**Figure 2.**
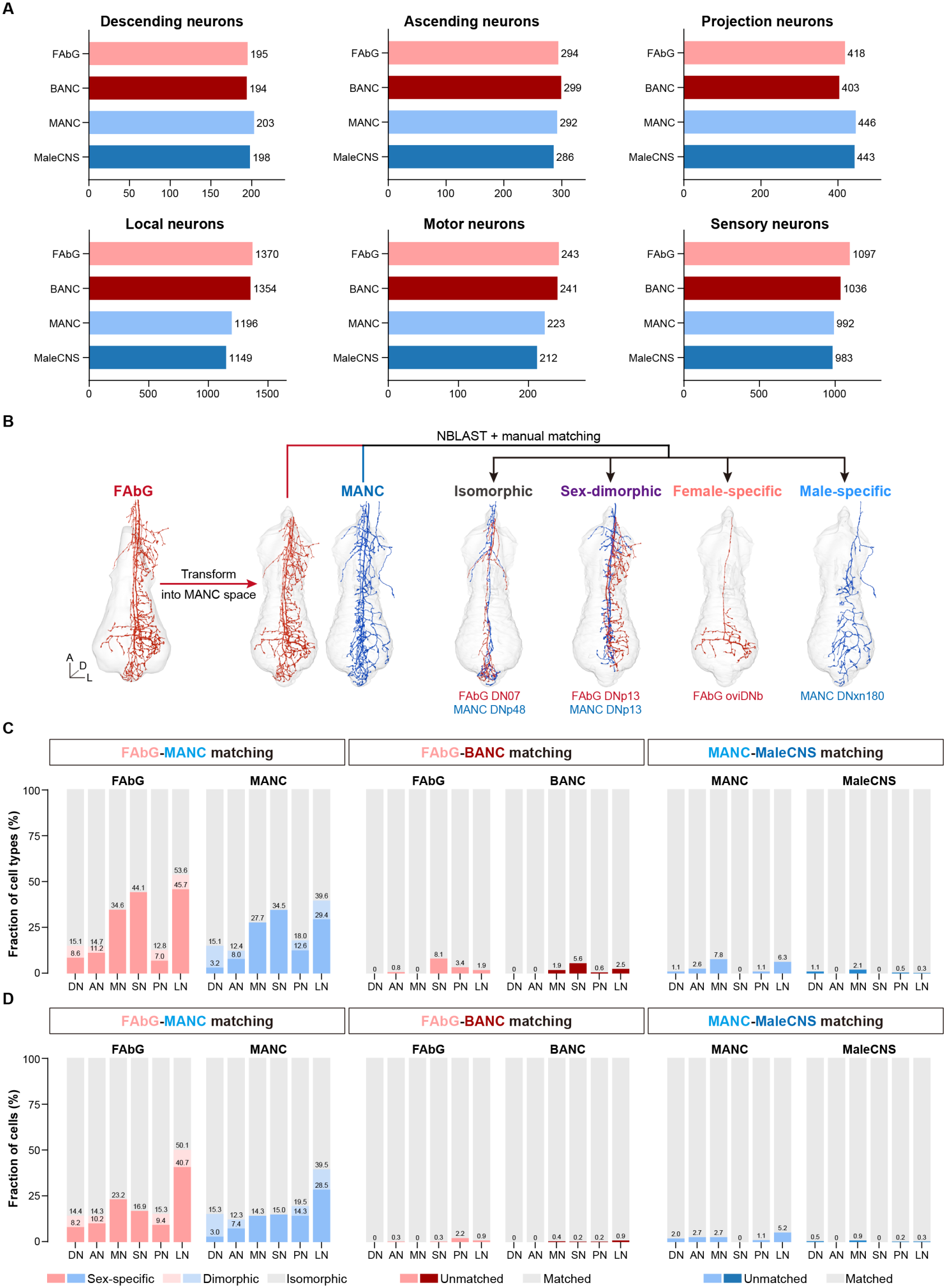
Cross-dataset cell-type matching. (A) Neuron population counts in abdominal ganglion across connectomes. (B) Schematic workflow for cross-dataset neuron matching between FAbG and MANC. (C-D) Fraction of cell types (C) and cell numbers (D) that are sex-specific/dimorphic/isomorphic in FAbG-MANC matching, and unmatched/matched in FAbG-BANC and MANC-MaleCNS matching in each super-class.

To identify sex differences within the AbG, we next matched the collection of 3265 stereotyped male neurons to the 3577 stereotyped female neurons. We classified cell types as isomorphic, dimorphic, or sex-specific following the criteria previously used to compare male and female brain connectomes^5^. Briefly, isomorphic cell types are those that are present in roughly equal numbers and similar morphology in all 8 AbG hemispheres (4 female, 4 male). Cell types that are present in similar numbers and positions in the 8 hemispheres and are reciprocal best matches between sexes, yet exhibit distinct morphologies in females versus males, were tagged as sexually dimorphic. Finally, those cell types that are present in all 4 hemispheres of one sex but have no reciprocal best match in the other were defined as sex-specific. By these criteria, we classified a total of 576 isomorphic, 59 sexually dimorphic, 153 male-specific and 258 female-specific cell types. Consistent with these classifications, NBLAST validation showed that sex-specific types had lower morphological similarity scores than matched types across datasets and corresponding left–right types within the same dataset (Figure S1). These sex differences are distributed across all neuronal superclasses, with typically ∼15% of cells and 10-30% of cell types in each class being either dimorphic or sex-specific (Figure 2C). LNs showed the highest proportions of dimorphic or sex-specific cells and cell types, reaching approximately 40∼50% in both FAbG and MANC. By comparison, only ∼5% of cells in the brain^5^ and ANs or DNs in other neuromeres of the VNC^28^ are sex-specific or dimorphic. Thus, as predicted, sex differences are much greater in the abdominal ganglion than in any other region of the CNS.

### Sex-specific SNs and MNs primarily enter and exit via the AbNT nerve

The abdominal ganglion is connected to the periphery through 3 paired lateral nerves (AbN2, AbN3, and AbN4) and a single fused terminal nerve, the abdominal trunk nerve (AbNT; Figure 3A)^29^. The lateral nerves innervate the sensory organs and muscles of the abdomen, with AbN3 and AbN4 also supplying the heart^30^, fat bodies and abdominal spiracles. AbNT targets the hindgut, rectum, and reproductive organs. We found that almost all sex-specific sensory neurons enter the AbG through AbNT (99% of male-specific SNs, 91% of female-specific SNs, Figure 3B). Similarly, the vast majority of sex-specific motor neurons exit via AbNT (80% in males, 66% in females), with the remainder exiting via AbN4 (Figure 3C). We expect that most if not all sex-specific SNs and MNs of the AbNT target the reproductive tract. The small number of MNs exiting via AbN4 suggest that there may also be unappreciated sex differences in circulation, metabolism, or respiration^31^.

**Figure 3.**
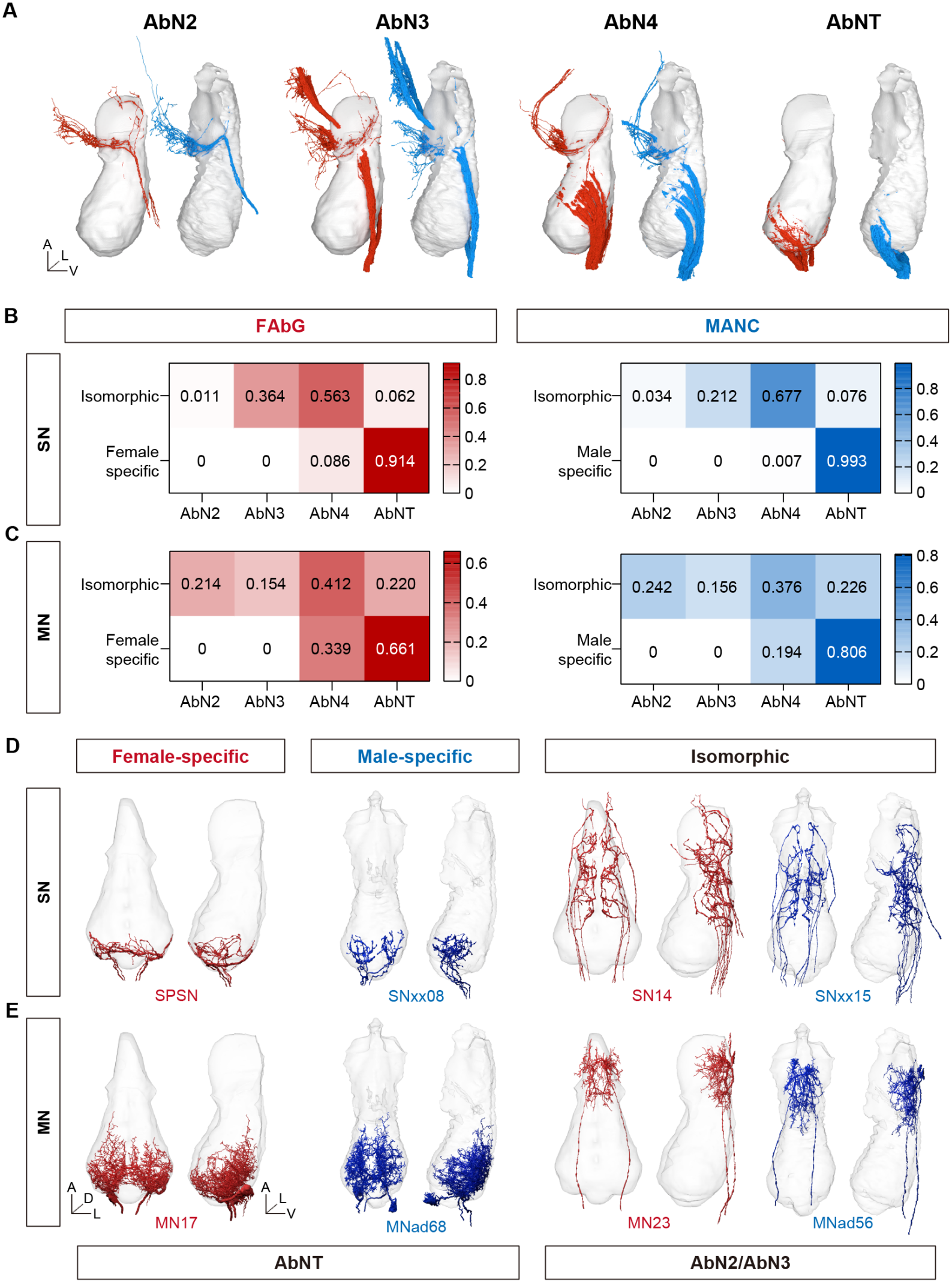
Sex-specific SNs and MNs preferentially enter or exit abdominal ganglion via AbNT nerve. (A) Schematic illustration of the nerves in abdominal ganglion (AbG). AbN2, second abdominal nerve; AbN3, third abdominal nerve; AbN4, fourth abdominal nerve; AbNT, abdominal nerve trunk. (B-C) Heatmaps showing the proportions of isomorphic or sex-specific SNs (B) and MNs (C) projecting through different nerves. (D-E) Example SNs (D) and MNs (E) projecting through different nerves.

### Sexually dimorphic neural connectivity in the abdominal ganglion

To test whether the connectivity of these sex-dimorphic and isomorphic neurons exhibits systematic sex differences, we compared the synaptic output patterns of matched cell types in FAbG and MANC. We first categorized DNs according to their sexual dimorphism label and quantified the fraction of their output that targets isomorphic, sex-specific, or sexually dimorphic downstream populations (Figure 4A). Isomorphic DNs predominantly targeted isomorphic types, whereas dimorphic DNs showed a strong and significant bias toward sex-specific and dimorphic downstream partners, with a higher output fraction than isomorphic DNs. (Figure 4A-4B).

**Figure 4.**
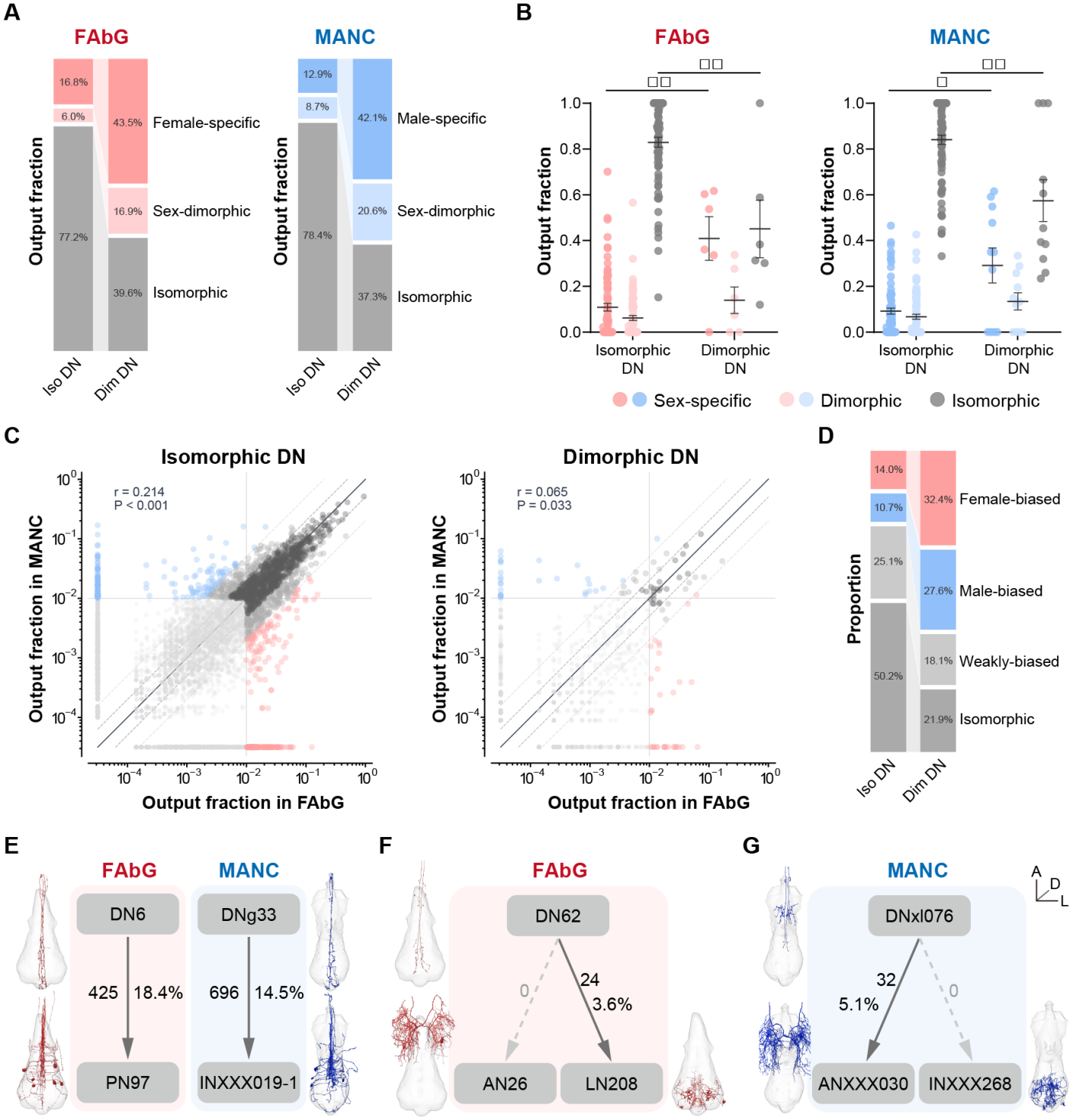
Sexual dimorphism of neural connectivity in abdominal ganglion. (A) Fraction of DN outputs to sex-specific, sex-dimorphic, and isomorphic targets across isomorphic and dimorphic DNs. (B) Fraction of DN outputs to sex-specific, sex-dimorphic, and isomorphic targets calculated by individual cell types across isomorphic and dimorphic DNs. \*\*\**P* < 0.001, \*\**P* < 0.01, \**P* < 0.05 Mann-Whitney test. Only type-level connections ≥ 20 synapses were included in the analyses of A-B. (C) Comparison of output weight (output fraction) from isomorphic DNs (left) and dimorphic DNs (right) to downstream isomorphic targets across FAbG and MANC. Black dots, isomorphic connection pairs with output weight ≥ 1% and female-male difference ≤ 2-fold; pink or blue dots, female- or male-biased connection pairs with output weights ≥ 1% and female-male difference ≥ 5-fold; dark grey dots, weakly-biased connection pairs with output weight ≥ 1% and female-male difference between 2- and 5-fold; light grey dots, connection pairs with weak output weights (≤ 1%). Output weights with zero value were assigned a baseline pseudo-count of 10-4.5 within the log-scale plots. (D) Proportions of different connection pairs with output weights ≥ 1% in (C) across isomorphic and dimorphic DNs. (E-G) Examples of isomorphic (E) and sex-biased (F-G) connection pairs shown with EM morphologies, synaptic connectivity, and output weights.

This bias was further evident when we examined individual synaptic connection pairs between matched cell types. For each corresponding connection pair involving an isomorphic or dimorphic DN and an isomorphic target, we compared the DN output fractions in FAbG versus MANC. Isomorphic DNs predominantly exhibited isomorphic connectivity across sexes, with similar output weight, although a minority of their connections were sex-specific or sex-biased (Figure 4C-4D). For instance, the isomorphic DN pair of DN6 in FAbG and DNg33 in MANC target a common set of projection neurons with very similar output weights, exemplifying this isomorphic pattern (Figure 4E). Dimorphic DNs, in contrast, showed substantially greater sex divergence, with a significantly higher proportion of sex-biased connections (Figure 4C-4D). This is exemplified by a dimorphic DN pair of DN62 in FAbG and DNxl076 in MANC: DN62 selectively projected to an isomorphic local neurontype (LN208) in females, whereas its male counterpart DNxl076 selectively targeted a different isomorphic cell type (ANXXX030), despite both target cell types being present in both sexes (Figure 4F). Thus, sexual dimorphism is expressed not only in the complement of cell types but also in the strength and specificity of synaptic connections from homologous neurons, and this expression is systematically more pronounced in neurons that are themselves sexually dimorphic.

### Functional prediction of clustered efferent and sensory neurons in the female and male abdominal ganglion

To infer the behavioural functions of uncharacterized neurons from their connectivity, we performed uniform manifold approximation and projection (UMAP)^32^ embedding followed by hierarchical density-based spatial clustering of applications with noise (HDSCAN) of efferent neurons (motor and endocrine neurons) based on the influence (a measure of indirect connectivity)^4^ they receive from descending neurons (Figures 5A-5D). This analysis separated efferent neurons into distinct clusters that correspond to previously described functional groups. One cluster contained several female-specific efferent neurons, including the CMU neurons previously reported^19^ to control oviposition (Figure 5B). These efferent neurons were selectively targeted by the reproductive descending neurons oviDNa, oviDNb, DNp13, vpoDN, and their downstream preMNs (Figure S2).

**Figure 5.**
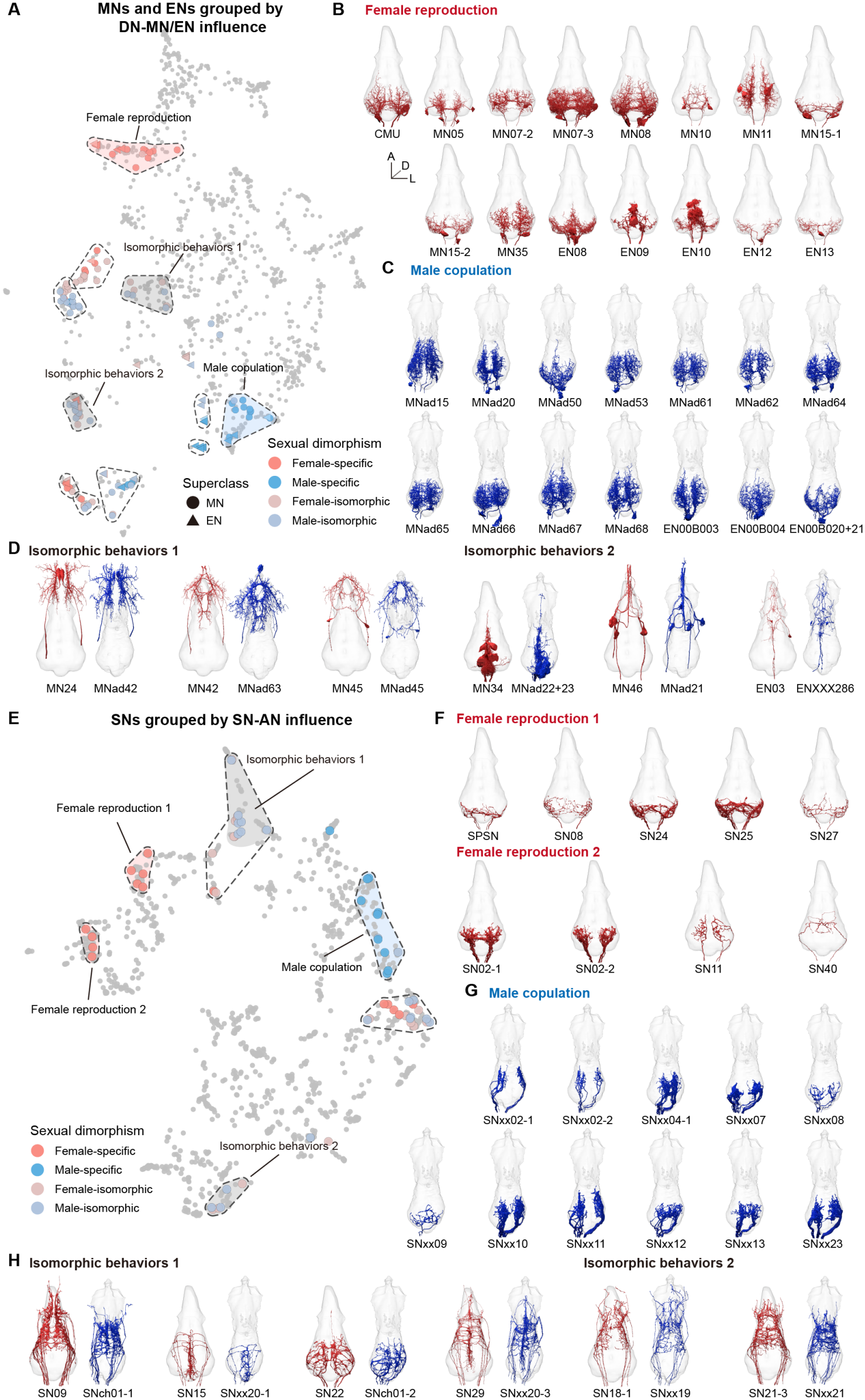
Functional prediction of clustered MNs, ENs, and SNs in the female and male abdominal ganglion. (A) UMAP embedding of MNs and ENs together with PNs and LNs from both FAbG and MANC, based on the influence they receive from DNs. MNs and ENs are coloured by their sexual-dimorphism annotation; PNs and LNs are shown in grey as background. Dashed outlines mark the MN+EN clusters identified by HDBSCAN on the 2D embedding. Coloured fills denote putative functional regions within these clusters. (B-D) Representative MNs and ENs with predicted functions from (A). (E) UMAP embedding of SNs together with PNs and LNs from both FAbG and MANC, based on their influence on ANs. SNs are coloured by their sexual-dimorphism annotation; PNs and LNs are shown in grey as background. Dashed outlines mark the SN clusters identified by HDBSCAN on the 2D embedding. Coloured fills denote putative functional regions within these clusters. (F-H) Representative SNs with predicted functions from (E).

Several male-specific efferent neurons formed a separate cluster, which included neurons predicted to control male copulation^14^ (Figure 5C). Additional clusters comprised isomorphic efferent neurons, which likely participate in common functions required in both sexes, including gut innervation^33-35^ (Figure 5D). For example, MN34/MNad22+23 release pigment-dispersing factor (PDF) to innervate the intestine and remotely control renal fluid secretion^35^.

Similarly, embedding of sensory neurons based on their influence on ascending neurons revealed clusters associated with sex-specific and shared sensory pathways (Figures 5E-5H). Some clusters were enriched for female-specific sensory neurons. One cluster comprised neurons innervating the female internal reproductive tract, including SPSNs that convey mating status^13^, together with SN24 and SN25 that innervate the oviduct^15-17^; Another cluster comprised SN02-1 and SN02-2 innervating the female hypogynial bristles^18^ (Figure 5F). Other clusters were enriched for male-specific sensory neurons predicted to be important for copulation (Figure 5G). Isomorphic sensory neurons were distributed across additional clusters (Figure 5H). For example, SN09/SNch01-1 and SN22/SNch01-2 detect noxious heat in both females and males^36^, while similar expression patterns of *gustatory receptors* (*Grs*) were observed in SN15/SNxx20-1, SN29/SNxx20-3, SN18-1/SNxx19, and SN21-3/SNxx21 between the sexes (e.g., Gr5a, Gr8a, Gr33a, and Gr61a)^37^. Meanwhile, previous work has suggested a role for inter-sensory connectivity in sensory information processing^38^. We therefore quantified intra-type connectivity of sensory neurons in both FAbG and MANC. We found that sensory neurons with strong intra-type connectivity were enriched in one cluster (Figure S3), suggesting that these neurons may share features of specialized sensory information processing. In addition, strong intra-type connectivity was also observed outside this cluster, including sex-specific hypogynial or genital bristle sensory neurons^14,18^ (SN02-1, SN02-2, and SNxx07) and Wheeler’s organ sensory neurons^39^ (SN17/SNpp01+02).

Clustering of descending neurons by their influence on motor neurons, and of ascending neurons by their influence from sensory neurons, further organized these populations into modules that correlated with their sex-dimorphism classification (Figures S4-S5). Together, these results demonstrate that connectivity-based clustering can accurately recover known behavioural circuits and generate testable predictions for neurons without prior functional annotation.

### Assortative connectivity across sex-specific, dimorphic, and isomorphic neuron types

We next examined the organization of connectivity from descending neurons to premotor neurons and motor neurons in greater detail. Classifying these neurons as either isomorphic, dimorphic, or sex-specific revealed a striking assortative pattern: isomorphic descending neurons predominantly connect to isomorphic premotor neurons and motor neurons, whereas dimorphic and sex-specific descending neurons preferentially target dimorphic and sex-specific premotor and motor neurons (Figure 6A-6B). This bias was statistically significant across individual cell types (Figure 6C). To test whether this principle extends to well-characterized behavioural circuits, we examined the connectivity of four descending neuron types important for female reproduction, including DNp13, vpoDN, oviDNa, and oviDNb (Figure 6D). These neurons almost exclusively targeted female-specific or dimorphic premotor neurons (Figure 6E-6F). For example, oviDNa and oviDNb allocated nearly 96% and 92% of their output, respectively, to specific or dimorphic premotor neurons, whereas isomorphic premotor neurons received only minor input from these reproductive descending neurons (Figure 6F). These female-specific DNs rarely projected directly to MNs but instead typically engaged at least one layer of premotor neurons, suggesting that the motor control of sex-specific reproductive behaviours involves multilayered regulation. Influence analysis confirmed that each of these reproductive descending neurons strongly and selectively drove distinct sets of motor neurons (Figure 6G). Interestingly, several motor neurons received convergent input from multiple reproductive DNs, suggesting that these common downstream targets may participate in multiple female-specific reproductive behaviours (Figure 6G). This assortative wiring logic thus ensures that sex-specific behavioural programs are routed through dedicated premotor and motor modules.

**Figure 6.**
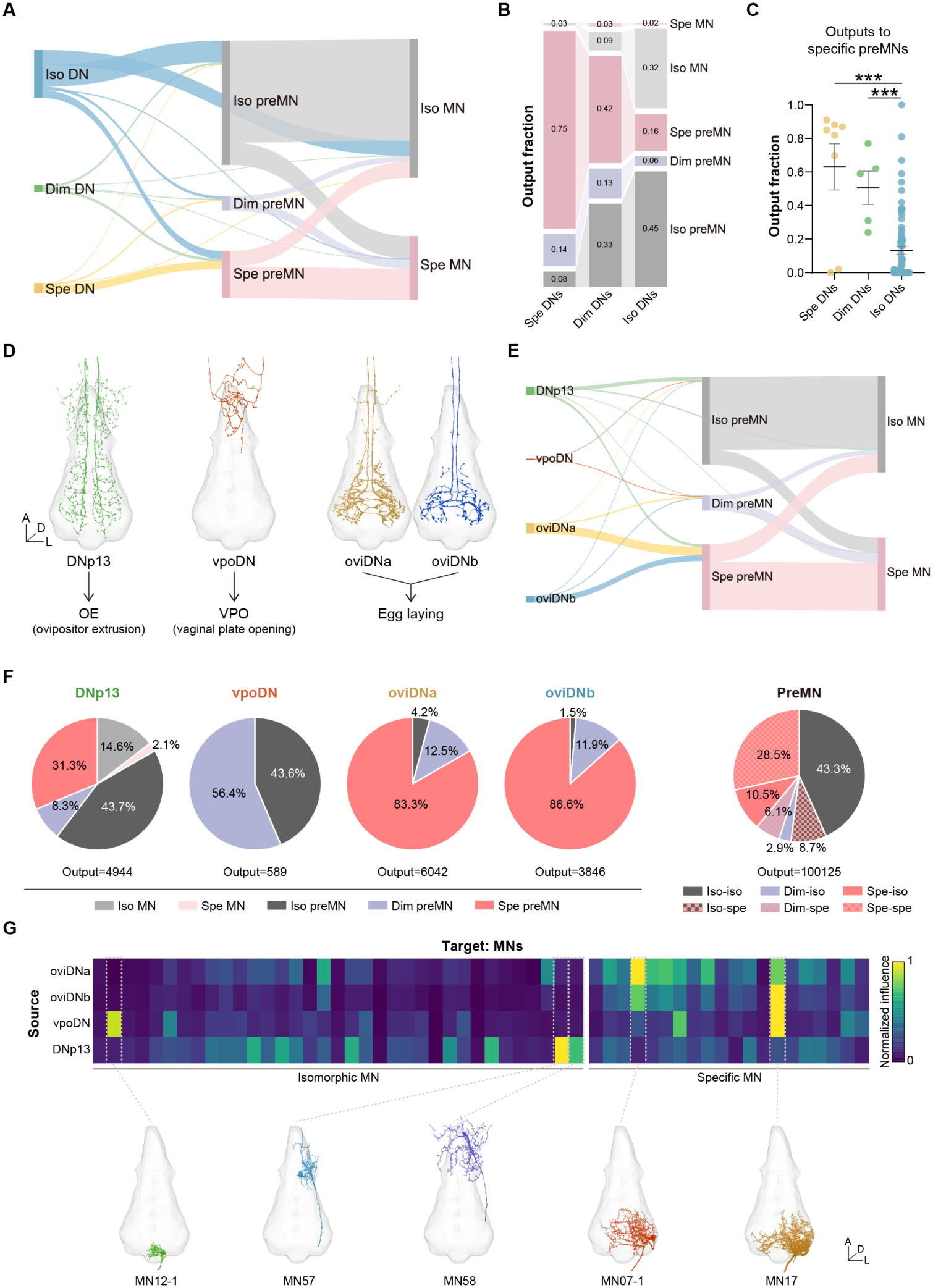
Assortative connectivity across sex-specific, dimorphic, and isomorphic neuron types. (A) Direct or indirect downstream connectivity proportion of specific, dimorphic, and isomorphic DNs targeting isomorphic or female-specific pre-MNs and MNs. Across this figure, only type-level connections ≥ 20 synapses were included in the analyses. Connections within the DN or MN populations were excluded from the analyses. The width of the connection lines indicates the connectivity strength. (B) Fraction of DN outputs to different targets, considering only outputs to preMNs and MNs. (C) Fraction of DN outputs to specific/dimorphic preMNs calculated by individual cell types, considering only outputs to preMNs and MNs. \*\*\**P* < 0.001, \**P* < 0.05 Mann-Whitney test. (D) EM morphologies of DNp13, vpoDN, oviDNa, and oviDNb controlling different reproductive behaviors. (E-F) Direct or indirect downstream connectivity of reproductive DNs targeting isomorphic or female-specific/dimorphic pre-MNs and MNs. The width of the connection lines in (E) indicates the connectivity strength. (G) Mean influence of reproductive DNs on MNs, and EM morphologies of example MNs with strong influence from reproductive DNs. Each row is normalized to the same range (0-1).

### Connectivity analysis reveals parallel pathways for female mating-state control

Mating induces persistent changes not only in female behaviour but also in reproductive and intestinal physiology^9,13,17,34,40-42^, requiring mating-status information to be coordinated with both central and peripheral reproductive and intestinal circuits. Sex peptide sensory neurons (SPSNs) constitute a major sensory pathway for detecting mating status and signal through SAG ascending neurons to regulate post-mating behaviours^9,13^. We therefore used the FAbG connectome to examine how mating-status signals are organized within the abdominal ganglion at synaptic resolution.

Consistent with previous functional studies, SPSNs provided strong synaptic input to SAG neurons (Figure 7B), recovering the canonical SPSN–SAG ascending pathway in the connectome. However, SPSN outputs were not restricted to SAG neurons. SPSNs also targeted the GABAergic local interneuron LN187-2, which provides inhibitory input to multiple motor neurons innervating hindgut and rectum^33-35^, including MN12-1, MN12-2, and MN34 (Figure 7B-7C). The post-mating silencing of SPSNs by sex peptide (SP) may thus disinhibit these motor neurons, providing a potential circuit-level explanation for the previously described SP-induced changes in post-mating gut physiology and excretion^34,42^. In addition, SPSNs indirectly target MN15-1, which is predicted to be reproduction-related (Figure 5A-5B), by a glutamatergic intrinsic neuron type LN194-1 (Figure 7B-7C). This connectivity suggests that similar post-mating disinhibition may also occur in the reproductive system. Thus, mating-status information diverges within the abdominal ganglion into at least two pathways: an ascending pathway through SAG that conveys reproductive state toward the brain and a local pathway that provides more direct access to abdominal motor circuits.

**Figure 7.**
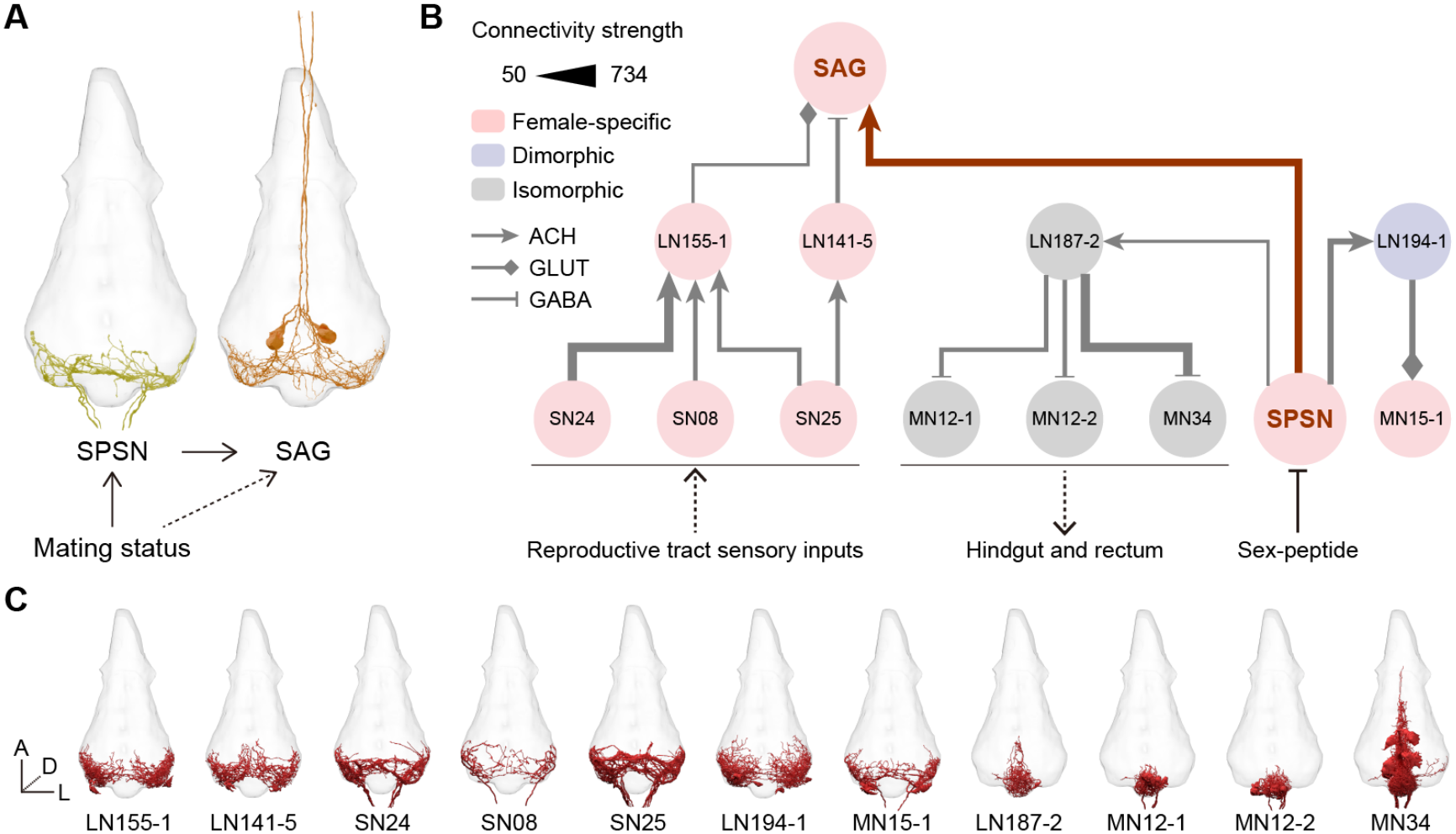
Connectivity analysis identifies novel key neurons associated with the SPSN–SAG pathway. (A) EM morphology of SPSN and SAG neurons conveying mating status. (B) SPSN–SAG pathway with upstream sensory inputs to SAG and downstream efferent outputs from SPSN. Only connections with connectivity weights ≥ 5% and type-to-type connections ≥ 20 were shown. The width of the connection lines indicates the connectivity strength. Dotted line indicates putative function based on literatures. (C) EM morphologies of the neurons in (B).

The connectome further revealed that SAG neurons receive sensory information beyond the direct SPSN pathway. Several additional sensory neuron types, including SN08, SN24, and SN25, provide strong input to two types of local interneurons, LN155-1 and LN141-5, which in turn targets SAG neurons (Figure 7B-7C). Based on their morphology and peripheral projections, these neurons, morphologically similar to SPSNs, are candidate sensory neurons of the reproductive tract. SAG neurons are therefore positioned to integrate distinct sensory signals arising from the reproductive system: SP-dependent mating-status information conveyed directly by SPSNs and additional inhibitory reproductive-tract sensory information relayed indirectly through LN155-1 and LN141-5. Such convergence may allow SAG neurons to integrate mating status with the ongoing physiological or sensory state of the reproductive tract before transmitting this information to the brain.

Together, these results show that the SPSN–SAG pathway is embedded within a broader abdominal network rather than functioning as an isolated sensory relay. Mating-status signals diverge into ascending and local motor pathways, while multiple reproductive sensory signals converge onto the ascending pathway. This architecture provides a structural substrate for coordinating mating state with ongoing reproductive sensory feedback and raises the question of how these ascending signals influence central circuits to establish the persistent behavioural state that follows mating.

### Sex-specific ascending pathways link mating to changes in central reproductive state

We next asked how mating-induced changes in reproductive state are communicated from the abdominal ganglion to the brain in females and males. Although the signals that trigger these state transitions are sex specific, mating produces a persistent change in mating state in both sexes. We therefore examined whether female and male mating-state signals are conveyed from the AbG to central reproductive circuits through analogous circuit architectures.

In females, the transfer of sex peptide (SP) during copulation induces a persistent transition from the virgin to the mated state^8-10,13^. SP acts through SPSNs in the reproductive tract, whose signals are relayed by SAG ascending neurons to the brain. Having identified additional sensory and ascending pathways associated with this circuit in the AbG (Figure 7), we next traced their connectivity into the brain (Figure 8A). In addition to SAG neurons, several other ascending neuron types receive direct or indirect input from reproductive-tract sensory neurons. Amongst these are the AN4 and AN5 neurons, with a morphology that matches the LSAN neurons, thought to convey a mechanosensory signal to the brain to suppress mating shortly after copulation^41^.

**Figure 8.**
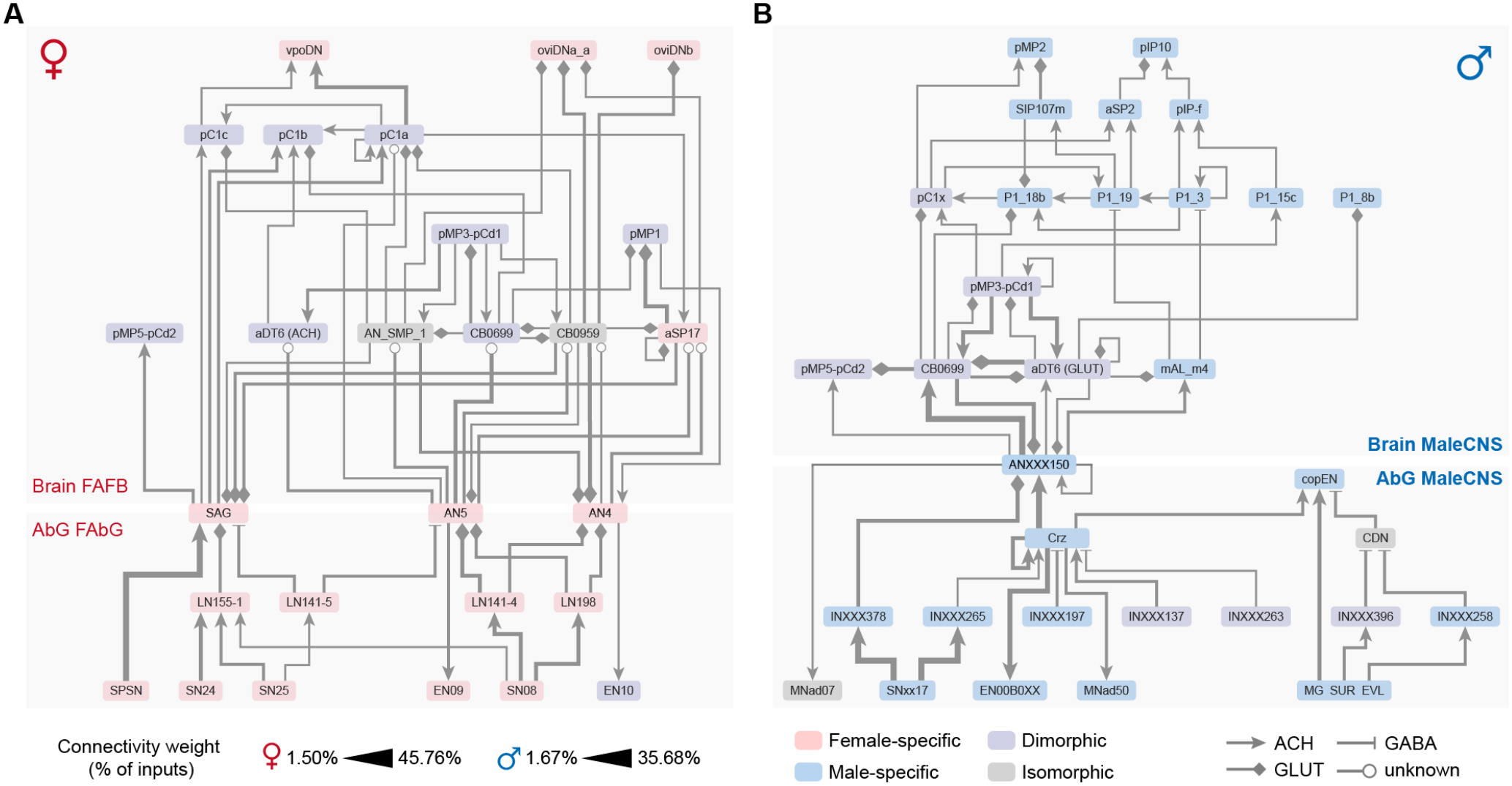
Ascending pathways linking mating to reproductive state. (A-B) Ascending pathways linking mating to reproductive state in females (A) and males (B). Key cell types with identified reproductive functions were included, and pathways connecting them were traced. Only connections with weights ≥ 1.5% (in the brain) or ≥ 5% (in the AbG), and type-to-type connections ≥ 20, were shown.

Within the brain, these ascending pathways target an interconnected network that includes pC1, aDT6 and several additional neuronal populations (Figure 8A). Our previous connectomic analyses identified pC1 neurons as major downstream targets of SAG neurons and further showed that pC1 neurons recruit distinct descending pathways, including vpoDN, oviDN and DNp13, to regulate different aspects of female reproductive behaviour. Other ascending pathways target overlapping components of this network, suggesting that distinct abdominal sensory pathways converge within central reproductive-state circuitry. Thus, the canonical SPSN–SAG pathway forms part of a broader body-to-brain network linking reproductive sensory signals to central circuits controlling female reproductive behaviour.

We next asked whether a comparable circuit organization links mating to changes in reproductive state in males. Mating similarly induces a persistent change in reproductive state in males, but through a distinct signaling mechanism associated with ejaculation. The male-specific Crz neurons (INXXX149), which are activated during ejaculation^43^, strongly target the male-specific ascending neuron ANXXX150, forming a pathway that conveys ejaculation-related information from the abdominal ganglion to the brain (Figure 8B). Within the brain, ANXXX150 distributes this signal to multiple neuronal populations associated with male reproductive behaviour, including mAL, aDT6, and pCd-related neurons^44-47^. Several of these neuronal populations have been implicated in suppressing male courtship and are closely associated with the P1-centered mating circuit^48^. This organization therefore raises the possibility that ejaculation-dependent Crz signaling is relayed through ANXXX150 to recruit central pathways that suppress P1-dependent mating drive, thereby promoting the transition to the male post-mating state.

Together, these analyses reveal a common organizational logic for mating-state pathways in females and males. Although reproductive-state signals originate from distinct sex-specific events and are conveyed to the brain through different ascending neurons, the resulting pathways engage partially overlapping central circuitry. In particular, comparison of the female and male networks identifies pC1-related populations and aDT6 as shared components, alongside additional sex-specific elements. These findings suggest that sex-specific signals associated with mating and ejaculation converge on overlapping central circuitry, providing a potential circuit architecture for generating persistent changes in reproductive state in both sexes.

## Conclusion

Our comparative connectomes reveal how neural sexual dimorphism is organized within the *Drosophila* abdominal ganglion, the major interface between the central nervous system and the reproductive organs. By comparing two independently generated connectomes from each sex, we could distinguish reproducible differences between males and females from variation between individuals or datasets. Our analysis reveals extensive sexual dimorphism at multiple levels, from neuronal composition to synaptic connectivity and the organization of functional circuits.

A striking feature of the AbG is the extent of its cellular sexual dimorphism. Sex-specific and dimorphic cell types are found across neuronal classes, while sex-specific sensory and motor neurons are strongly associated with the AbNT, which innervates the reproductive tract and other terminal abdominal organs. This organization differs from that reported for the brain. In the brain, most neurons are shared between the sexes, and sexually differentiated neurons are relatively sparse and concentrated in higher-order regions. The AbG therefore represents a distinct form of neural sexual differentiation, positioned at the interface between sexually differentiated peripheral organs and central circuits.

Sexual dimorphism in the AbG extends beyond neuronal composition to synaptic connectivity. Isomorphic neurons generally retain similar connectivity between males and females, suggesting that much of the shared circuit architecture is conserved across sexes. In contrast, morphologically dimorphic neurons show substantially greater divergence in their synaptic partners and connection strengths. Importantly, this divergence can occur even when the relevant downstream cell types are present in both sexes, indicating that it is not simply a consequence of differences in downstream cell-type composition.

At the circuit level, sexually differentiated pathways show a clear assortative organization. Sex-specific and dimorphic descending neurons preferentially connect with sex-specific or dimorphic premotor and motor neurons, whereas isomorphic descending neurons predominantly engage isomorphic downstream pathways. This organization is particularly evident in female reproductive circuits, where reproductive descending neurons direct most of their output through sexually differentiated premotor populations. These findings show that sexual dimorphism is aligned across successive stages of descending pathways, rather than being distributed independently across individual cell types.

Beyond revealing these organizational principles, the connectome provides a basis for inferring the functions of uncharacterized neurons. Connectivity-based clustering grouped sensory and motor neurons into modules corresponding to known functional pathways, including female reproductive, male copulatory, and shared sensorimotor circuits. The alignment of these connectivity-defined modules with known functional groups suggests that connectivity profiles can provide informative predictions of neuronal function. Uncharacterized neurons that cluster within these modules therefore represent candidates for specific sensory or motor functions that can be tested through functional experiments.

The FAbG connectome further reveals how specific reproductive pathways are structured within the AbG. The female mating-state circuit provides one such example. The canonical SPSN–SAG pathway is embedded within a broader network, in which SPSN signals diverge into ascending and local pathways, while SAG neurons receive additional sensory input indirectly through local interneurons. Thus, rather than serving simply as a relay for mating-status information, the AbG provides a circuit architecture in which reproductive signals can be distributed to local pathways and integrated before being transmitted to the brain.

Tracing these ascending pathways into the brain reveals shared features in the central organization of mating-state circuits. In females, SAG neurons directly target pC1. One of the additional ascending populations may correspond to LSAN, which targets pC1 indirectly. Comparison with the male pathway further reveals partially overlapping central circuitry, with pC1, aDT6 and pMP3-pCd1 emerging as shared components in both sexes, alongside additional sex-specific elements such as aSP2 and aDT2 in males. Thus, although mating and ejaculation generate distinct signals that reach the brain through sex-specific ascending pathways, these signals may engage a common set of central circuit elements. This organization suggests that persistent reproductive states in females and males may be built around partially shared central circuitry that is differentially accessed and modulated in each sex.

More broadly, the FAbG connectome provides a foundation for systematically investigating brain–body interactions in *Drosophila*. Together with emerging genetic and anatomical resources for peripheral organs, it should enable defined sensory, motor and visceral pathways to be linked to specific organs, cell types and physiological processes. Integrating these peripheral maps with whole-CNS connectomes offers the prospect of tracing complete circuits between the brain and body, ultimately revealing how signals from internal organs are integrated with central circuits to coordinate physiology and behaviour.

## Methods

### FIB-SEM Sample Preparation

One Durcupan embedded Female *Drosophila* sample containing a complete abdominal ganglion region, was first mounted to the top of a 1 mm copper post which was in contact with the metal-stained sample for better charge dissipation, as previously described^23^. A small vertical sample post was trimmed to the Region of Interest (ROI) with a width of 150 µm and a depth of 130 µm in the direction of the ion beam for each sample. The trimming was guided by X-ray tomography data obtained by a Zeiss Versa XRM-510 and optical inspection under a microtome. Thin layers of conductive material of 10-nm gold followed by 100-nm carbon were coated on the trimmed samples using a Gatan PECS 682 High-Resolution Ion Beam Coater. The coating parameters were 6 keV, 200 nA on both argon gas plasma sources, 10 rpm sample rotation with 45-degree tilt.

### FIB-SEM 3D large volume imaging

This FIB-SEM prepared sample was imaged by a customized Zeiss Merlin FIB-SEM system previously described^22-24^. The block face was imaged by a 3 nA electron beam with 1.2 keV landing energy at 6 MHz scanning rate. The x-y pixel resolution was set at 8 nm. A subsequently applied focused Ga+ beam of 15 nA at 30 keV strafed across the top surface and ablated away 8 nm of the surface. The newly exposed surface was then imaged again. The ablation – imaging cycle continued about once every minute for four weeks to complete the FIB-SEM imaging. The sequence of acquired images formed a raw imaged volume, followed by post processing of image registration and alignment using a Scale Invariant Feature Transform (SIFT) based algorithm. The aligned stack consists of a final isotropic volume of 130 x 130 x 260 µm^3^ with 8 x 8 x 8 nm^3^ voxel size throughout entire abdominal ganglion volume, which can be viewed in any arbitrary orientations.

### EM Volume Segmentation

The supervoxel segmentation for the FAbG volume used the same multi-scale flood filling network model that was trained for the hemibrain and MANC datasets^2,26^. The models operated at 32 x 32 x 32 nm^3^, 16 x 16 x 16 nm^3^, and 8 x 8 x 8 nm^3^ resolution, with the latter used to fill gaps left by the lower-resolution models. Agglomeration was performed using the same models. Agglomeration constraints were applied to forbid merges between backbone segments as described in the next section. We trained a new semantic segmentation model to identify glia, which were excluded from agglomeration. The semantic model architecture is similar to the one used in MANC, but with fewer output classes.

### EM Volume Proofreading

Automated neuropil segmentation does not produce error-free reconstructed neurons, so manual proofreading was required to identify and correct errors in the segmentation. We used a combination of software tools for connectomic reconstruction including NeuTu^49^, neu3^50^, DVID^51^, and Neuroglancer^52^. In total, we spent approximately 1 proofreader-year of effort across all protocols.

The FAbG EM volume includes the entirety of the ANm neuropil, but also includes part of the left and right LegNP (T3) neuropils and a very small portion of the HTct (UTct-T3) neuropils. We focused the majority of our proofreading effort on the neurons that innervate the ANm compartment.

Preliminary proofreading commenced using the base FFN supervoxel segmentation, before the automated agglomeration was completed and loaded into the database. We first examined the largest ∼8k supervoxels in the volume and discarded those which belonged to glia or appeared not to belong to neurons that intersect the ANm. Undersegmented supervoxels were set aside to be corrected in a later phase or proofreading.

The remaining supervoxels were used as starting seeds to construct larger objects via manual merges, resulting in ∼3k neuron "backbones". The backbones from this preliminary proofreading phase were used to specify constraints during the automated agglomeration procedure, preventing false merges between backbone objects. The agglomeration procedure applied additional merges onto the backbone objects (and unexamined objects), greatly increasing the fraction of synapses captured by the backbones in the volume.

Once the agglomeration was applied to the dataset, the bulk of the remaining proofreading work was performed via "bottom-up" protocols first established for the hemibrain dataset^26^ and employed in subsequent reconstructions^2,5,53^. We examined the list of the largest 5k agglomerated objects in the ANm and corrected false merges via our "cleaving" protocol. Then we focused on correcting false splits in the dataset by examining "orphan" segments in the ANm with at least 50 synapses and finding merges to a backbone segment. Separately, we manually tagged 3,590 somas via point annotations. These were used to identify neuron segments which were lacking their soma and cell body fiber, and those false splits were corrected, too. Finally, the process of assigning cell types can reveal errors which had been missed during the bottom-up phases of proofreading. Such errors were identified and fixed in ad hoc fashion as they arose.

### Synapse and neurotransmitter prediction

We performed synapse prediction using the methods described in the MANC VNC reconstruction^2^. 4 cubes of 500^3^ voxels were densely annotated with presynaptic T-bars, containing in total 406 T-bars. This ground-truth was used to fine-tune the detector used in the MANC reconstruction. A 300^3^-voxel subset of each cube was also further densely annotated with post synaptic partners, and used to fine-tune the PSD detector used in the MANC reconstruction.

Neurotransmitter prediction was performed using an existing CNN approach^54^. A prediction model trained on data from the maleCNS reconstruction^5^ was subsequently fine-tuned for FAbG.

### Cell-type annotation

FAbG neurons were first classified into different super-classes based on their projection pattern and general functions. To verify the projection source or target of FAbG neurons, we performed cross-dataset matching between FAbG and BANC datasets. Neurons contained entirely within the FAbG volume were annotated as local interneurons, while project neurons project to/from the other parts of VNC but not the brain. Endocrine neurons were defined as the neurons exiting one or more nerves from AbG, and differ from motor neurons in their putative neurosecretory function based on literature and annotations from other datasets. Further, neurons in each superclass were classified into different cell types based on morphology (by NBLAST^27^, and followed by manual inspection and correction). Functional annotations were assigned to some cell types (like oviDN) by EM-LM morphology comparisons with literature.

### Cross-dataset cell-type matching

For FAbG and MANC matching, FAbG neurons were transformed into MANC-ANm space by a B-spline transform (Elastix^55^) based on rendered synapse clouds of both FAbG and MANC-ANm. For FAbG and BANC matching, BANC neurons in JRCVNC2018F template^56^ space were transformed into FAbG space by similar approach [here we used the BANC skeletons in JRCVNC2018F space provided by Alex]. The skeletons were pruned to remove branches smaller than 5 mm before transformation. A combination of NBLAST and manual review were used to identify morphological matches, and connectivity was used to help the female-female matching. During matching, MANC and BANC neurons were reclassified according to the same criteria as those of FAbG. Only neurons with sufficient cell-type-defining morphological features in AbG were included in cross-dataset cell-type matching. In FAbG and MANC matching, the cell types share the same morphology between females and males are defined as isomorphic neurons; the cell types only exist in one sex are defined as sex-specific neurons; the cell types shared similar morphology in most parts but exhibit clear and consistent morphological differences (like extra branches) are defined as sex-dimorphic. SNs and MNs were only annotated as isomorphic or sex-specific due to their smaller size and limited morphological characteristics. The intact projection morphology from BANC were referred to in identification of sex-dimorphic cell types.

For the matching between the two male datasets, cell-type correspondences provided by the MaleCNS dataset were used as a reference. The reannotated MANC classification obtained from the FAbG–MANC matching was kept fixed, and each matched pair was manually inspected and refined.

### NBLAST scoring

Cell-type classification in the FAbG dataset and cross-dataset cell-type matching were evaluated by NBLAST. Spatial transformations before NBLAST were performed as described above, and all left neurons were mirrored to the right side. All-by-all NBLAST was then run and the reciprocal NBLAST score (the minimum of the forward and reverse scores) for each neuron pair was used for subsequent analyses.

For each type pair in FAbG L-R matching, each mirrored-left neuron of type A was assigned its highest reciprocal NBLAST score among all right neurons of type B. The type-pair score was calculated as the mean of these per-neuron best scores, averaged over two directions (left to right and right to left). Within-type and between-type scores were compared to evaluate the cell-type classification.

For cross-dataset matching, the same bidirectional best-match scoring procedure was applied between FAbG and BANC/MANC neurons. For each type pair across datasets, each neuron of type A was assigned its highest reciprocal score against neurons of type B, and the type-pair score was calculated as the mean of these per-neuron best scores averaged over both directions. Matched-type, non-matched-type, and sex-specific type-pair scores (for FAbG-MANC matching) were compared to evaluate the cross-dataset matching.

Distributions of type-pair NBLAST scores were plotted as histograms with a bin width of 0.05, with bin heights normalized to the fraction of type pairs.

### Nerve identification and annotation

The abdominal nerve regions of MNs and SNs in the FAbG dataset were manually annotated according to the systematic nomenclature and anatomical definitions described by Court et al. ^29^. AbN2, AbN3, AbN4, and AbNT were considered in our analyses, whereas AbN1 was excluded because its fibers are predominantly located in T3. For MNs and SNs in the MANC dataset, nerve-region annotations were directly adopted from the database.

### Connectivity analyses

The connectivity analyses were performed with custom python scripts. The connectivity networks were visualized using yEd Graph Editor.

For each presynaptic-postsynaptic neuron-type pair, the connectivity weight was calculated as the synaptic connectivity between the two neuron types divided by the total synaptic inputs to the postsynaptic neuron type within the specific ROI (AbG or brain). And the output weight (output fraction) was calculated as the synaptic connectivity between the two neuron types divided by the total synaptic outputs of the presynaptic neuron type. Thresholds used in the analyses are specified in the corresponding figure legends.

### UMAP analysis

For the influence-based UMAP embeddings, influence values^4^ were calculated from source neuron types to target neuron types separately in FAbG and MANC datasets. Within each dataset, the influence was normalized to 0-1 for each source type in DN and SN embeddings, and for each target type in AN and MN embeddings. The female and male matrices were then merged along the feature axis. For isomorphic type pairs present in both datasets, the corresponding types shared a common feature axis while retaining their respective dataset-specific influence values. Types lacking an isomorphic counterpart were assigned separate feature axes, with their influence values set to zero in the opposite-sex dataset. The merged matrix was normalized again per analysed type and log1p-transformed. Types whose profile remained uniformly zero were excluded. Since the superclasses of interest contained relatively few types, PN and LN types of both datasets were included in the embedding as unlabelled grey reference points in order to estimate the manifold on a larger and more complete set of cell types, but were not included in all subsequent analyses.

UMAP embeddings were computed using the Python package *umap-learn* (version 0.5.12)^32^, with cosine distance and identical settings across all four superclasses (MN, AN, SN, and DN): n_neighbors = 30, min_dist = 0.1, spread = 0.8, and random_state = 42, with all other parameters set to their default values. Cell types were clustered on the two-dimensional UMAP embeddings using hierarchical density-based clustering (HDBSCAN)^57^, as implemented in the Python package *hdbscan* (version 0.8.43)^58^. The min_cluster_size parameter was set to 5 for all superclasses, whereas min_samples was set to 5 for DN, and to 3 for MN+EN, AN and SN. PN and LN were excluded from clustering. The default excess-of-mass (EOM) cluster-selection method was used. Unassigned cells were assigned to their nearest cluster only when the assignment preserved a single, compact cluster region without splitting, excessive elongation, or overlap with other clusters. Cells separated from their nearest cluster by a spatial gap were retained as unassigned. One SN cluster was further subdivided based on within-cluster spacing (an internal gap exceeding 20× the median nearest-neighbour spacing of SNs). The silhouette scores for the final clusters were 0.65, 0.53, 0.63, and 0.64 for MN+EN, AN, SN, and DN, respectively. 5.1% of MN+EN and 21.4% of DN cell types remained unassigned, while all AN and SN cell types were assigned to clusters. Cluster boundaries were delineated using alpha shapes (α = 0.8), as implemented in *alphashape* (version 1.3.1).

### Neuronal morphology visualization

Neuronal skeletons and AbG meshes from FAbG, MANC, and MaleCNS datasets were obtained from neuPrint, and the skeletons were converted to OBJ format. Neuronal morphologies were rendered using Blender 5.0.0.

## Data availability

Neuron reconstructions, annotation, and synaptic connectivity are available via the neuPrint connectomics platform (https://neuprint-fabg.janelia.org/?dataset=fabg&qt=findneurons). Image volumes and bulk data exports are available for download from Google Cloud Storage.

## Use of AI tools

ChatGPT, Gemini, and DeepSeek were employed to assist with the development and debugging of analysis codes. ChatGPT was also used to improve the clarity and consistency of the manuscript text. The authors reviewed and verified all code, analyses, and text.

## Acknowledgements

We thank C. Mooney, N. Forknall, B. Canino, G. Hopkins, S. Finley for proofreading, and K. Cury, R. Axel, L. Scheffer. D. Adjavon, and S. Plaza for discussions and assistance. This project was funded by the Howard Hughes Medical Institute (to SB, HFH and BJD), a National Science and Technology Major Project (2022ZD0206300 to FW), the Lingang Laboratory (LG-QS-202203-04 to FW), and a National Health and Medical Research Council Investigator Grant (2043505 to BJD).

## Author contributions

SP, CSX and HFH, sample preparation and imaging; MJ and SB, neuron instance segmentation; HO, image registration; GH, synapse prediction; DC, EM, MC, and NS, proofreading; JZ, annotation and connectome analysis, with contributions from ASB, DC, QW, KW, and XZ. SB coordinated efforts at Janelia, FW in Shanghai, and BJD initially at Janelia, subsequently in Brisbane. The manuscript was written by JZ, BJD and FW, with input from ASB, SB, SP, and CSX.

---

**Figure S1.**
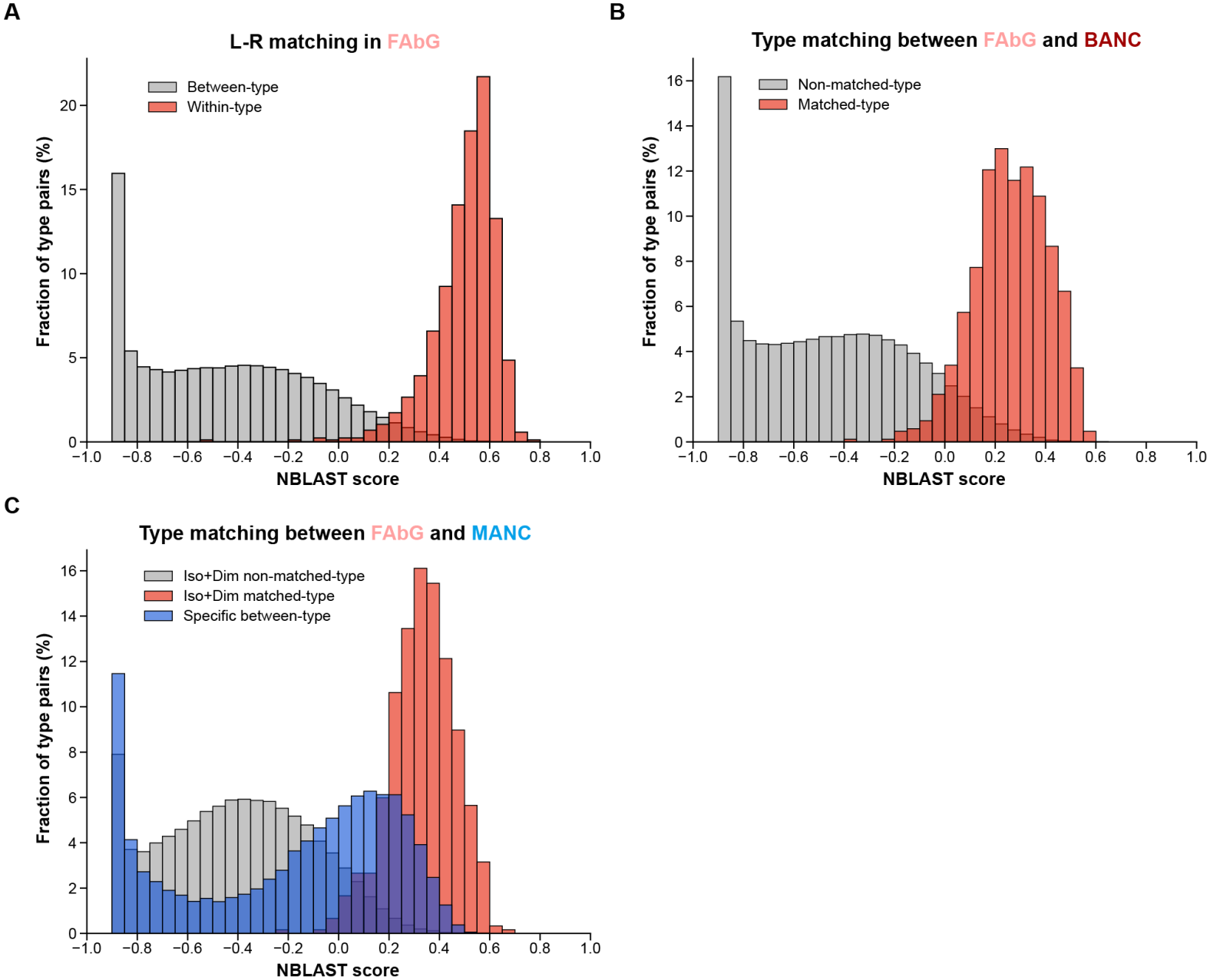
NBLAST-based validation of cell-type classification and cross-dataset cell-type matching. (A) Distribution of reciprocal NBLAST scores for within-type (red) and between-type (gray) left-right comparisons in FAbG dataset. (B) Distribution of reciprocal NBLAST scores for matched-type (red) and non-matched-type (gray) comparisons between FAbG and BANC datasets. (C) Distribution of reciprocal NBLAST scores for matched (red) and non-matched (gray) isomorphic and dimorphic types between FAbG and MANC datasets, and between-type comparisons among sex-specific types (blue).

**Figure S2.**
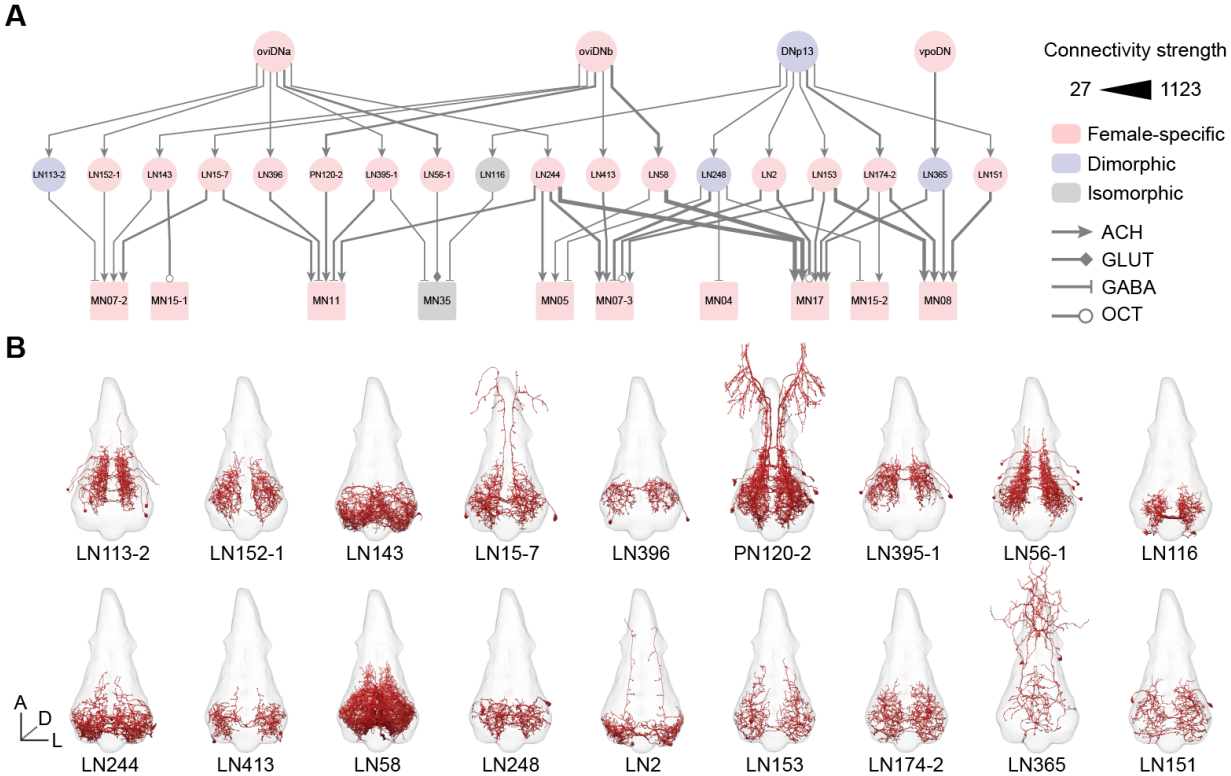
Connectivity between reproductive DNs and MNs. (A) Direct and two-step indirect connections between reproductive DNs (oviDNa, oviDNb, DNp13, and vpoDN) and MNs in the female reproduction behavior cluster (Figure 5A-5B). Only connections with connectivity weights ≥ 1.5% and type-to-type connections ≥ 20 were shown. The width of the connection lines indicates the connectivity strength. (B) EM morphologies of the preMNs in (A).

**Figure S3.**
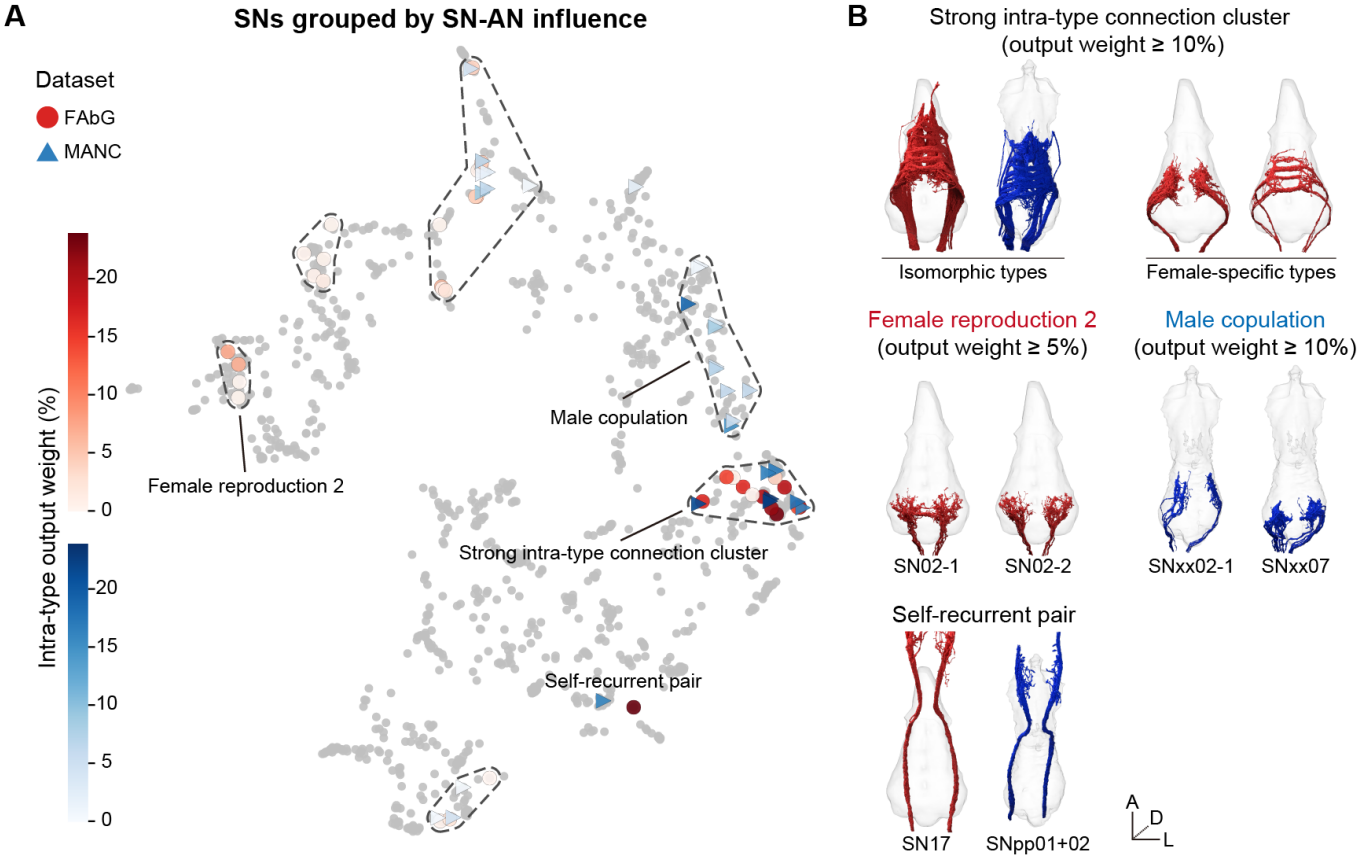
Intra-type connectivity of SNs in the female and male abdominal ganglion. (A) UMAP embedding of SNs together with PNs and LNs from both FAbG and MANC, based on their influence on ANs. SNs are colored by their intra-type output weight (output fraction); PNs and LNs are shown in grey as background. Dashed outlines mark the SN clusters identified by HDBSCAN on the 2D embedding. (B) Representative SNs from (A).

**Figure S4.**
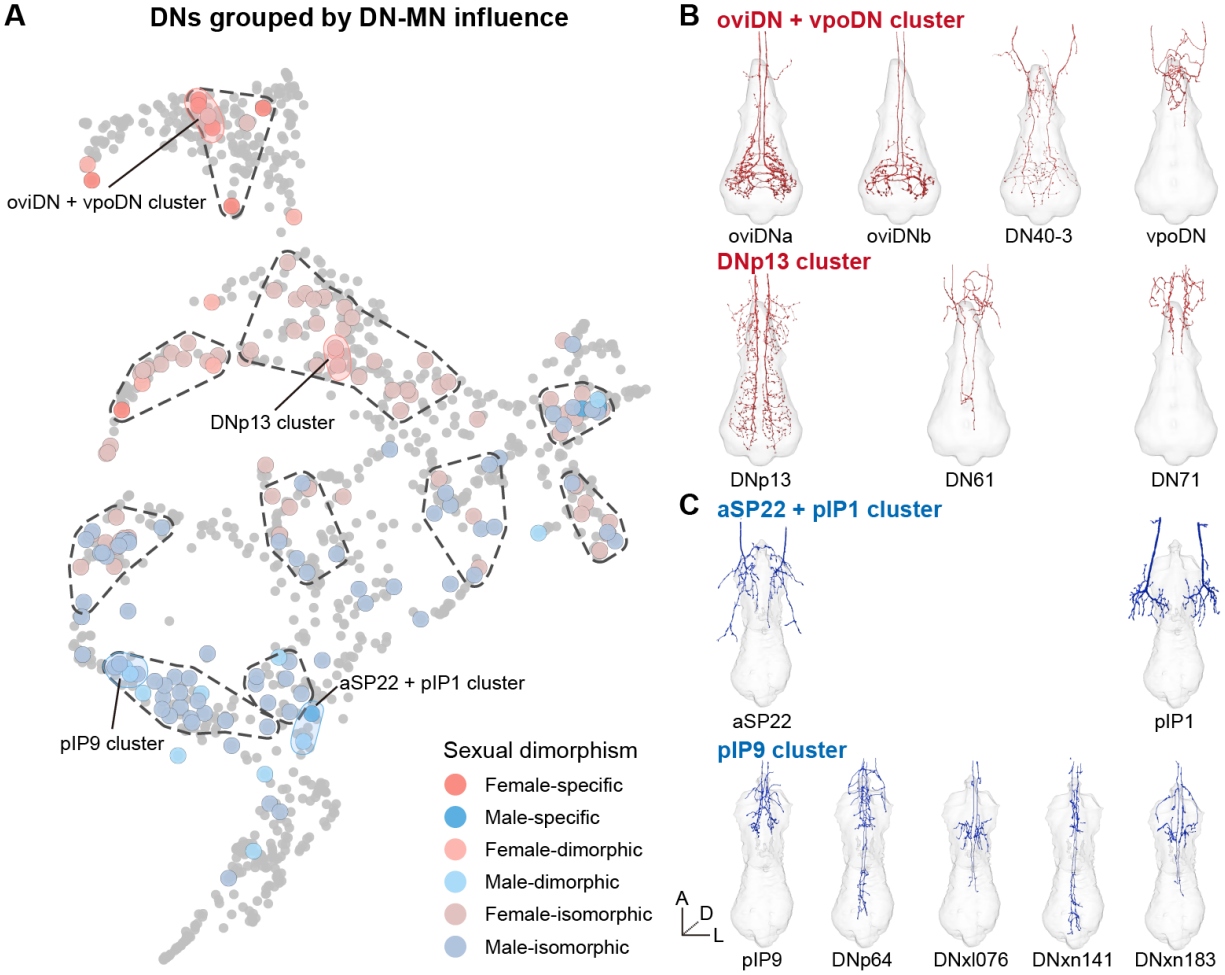
Functional prediction of clustered DNs in the female and male abdominal ganglion. (A) UMAP embedding of DNs together with PNs and LNs from both FAbG and MANC, based on their influence on MNs. DNs are coloured by their sexual-dimorphism annotation; PNs and LNs are shown in grey as background. Dashed outlines mark the DN clusters identified by HDBSCAN on the 2D embedding. Coloured fills denote putative functional regions within these clusters. (B-C) Representative DNs from (A).

**Figure S5.**
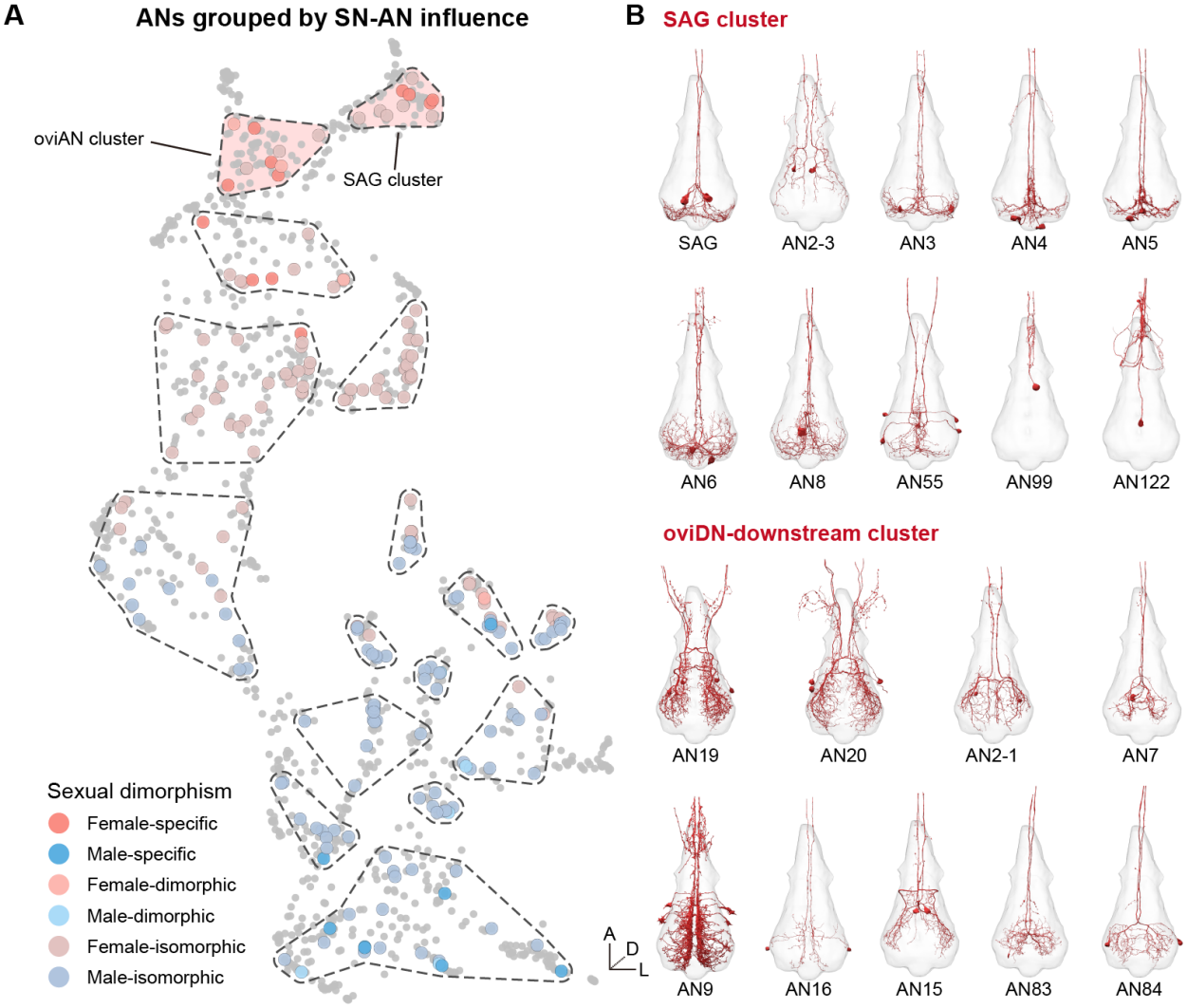
Functional prediction of clustered ANs in the female and male abdominal ganglion. (A) UMAP embedding of ANs together with PNs and LNs from both FAbG and MANC, based on the influence the receive from SNs. ANs are coloured by their sexual-dimorphism annotation; PNs and LNs are shown in grey as background. Dashed outlines mark the AN cluster identified by HDBSCAN on the 2D embedding. Coloured fills denote putative functional regions within these clusters. (B) Representative ANs from (A).

**Figure S6.**
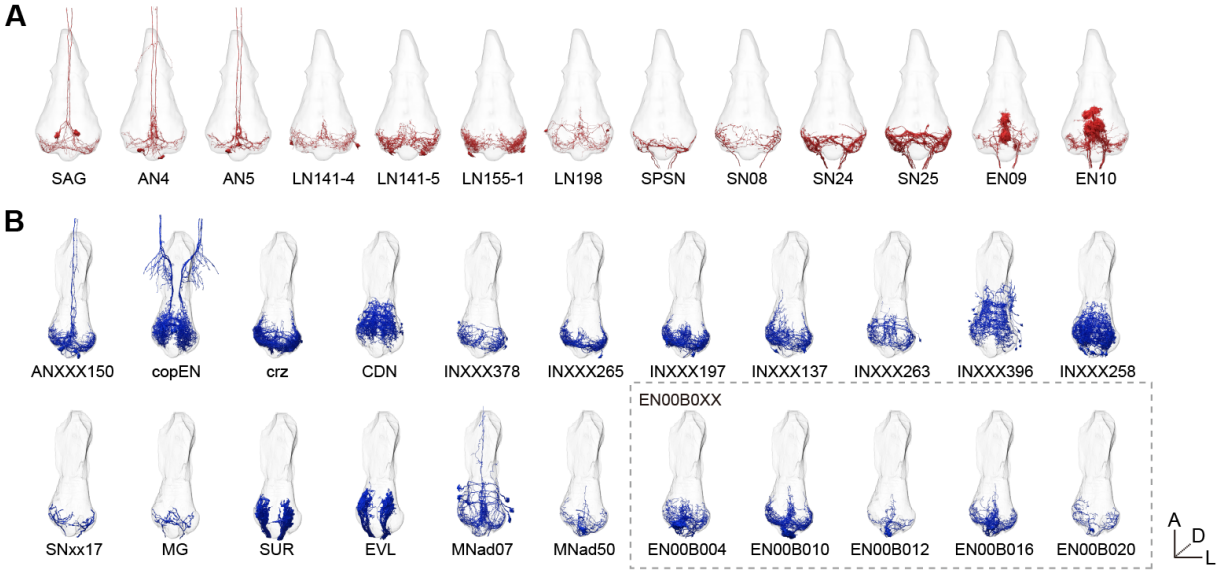
AbG neurons in the ascending pathways linking mating to reproductive state. (A-B) EM morphologies of the AbG neurons in (Figure 8A) and (Figure 8B).

